# A phylogeny-aware test for substitution bias in the third codon position extends the annotation of coding regions in the *Mycobacterium tuberculosis* genome

**DOI:** 10.64898/2026.11.30.770190

**Authors:** Nicholas T. Underhill, Jennifer Stiens, Sharon L. Kendall, Irene Nobeli

## Abstract

A high-quality annotation of the locations of coding regions in a genome is key to many downstream analyses. The reference genomes of many important pathogens, such as *Mycobacterium tuberculosis*, were assembled in the early years of high-throughput sequencing and their annotation can date back decades. Such annotations can be improved using data that have since become available.

Here, we leverage the large number of sequences of *Mycobacterium tuberculosis* isolates available from the CRyPTIC consortium project, to propose a phylogeny-aware statistical test for the identification of coding versus non-coding regions in the genome. The test reveals several additional putative coding regions, many of which can be confirmed by more recent annotation pipelines. In addition, the test suggests some corrections to the annotated start codons, providing extensions to the existing CDS annotation.

**Impact statement:** A sequenced but unannotated genome is of limited value; rather it is the annotation of genes and regulatory regions in the genomic sequence that allow us to understand how the genome is used by an organism. Separating coding from non-coding regions is an important but deceptively simple first step in annotation. Importantly, mistakes here can propagate in downstream analyses, potentially leading to erroneous results and conclusions. We show in this study that even very well-established annotations, such as the one for the pathogen *Mycobacterium tuberculosis*, can still be improved by leveraging data from large sequencing projects of isolates from the same species. We construct and use a statistical test that both suggests the extension of some existing regions and reveals additional putative coding regions. Some of these results are supported by more recent annotation pipelines, suggesting they are worth validating experimentally.

**Data summary:** The authors confirm all supporting data, code and protocols have been provided within the article or through supplementary data files. Relevant scripts and data are deposited on Zenodo: https://doi.org/10.5281/zenodo.21788324

## 4. Introduction

The annotation of genome assemblies with protein-coding regions (CDS) is a deceptively simple task: translation relies on start and stop codons and so these can be used to define open reading frames (ORFs) and by extension, the putative proteins that are encoded by a genomic sequence. Further use of sequence and structure similarity to known proteins helps assign functions to newly identified protein-coding regions, resulting in more informative annotations of genomes. Yet, even for prokaryotic genomes, where the absence of splicing simplifies predictions of the protein-coding regions, accurately identifying all CDS in a genome remains a challenge. This is evident in the differences in predictions depending on the software and level of manual curation and the continuous updating of annotations of even model prokaryotes. Issues such as overlapping ORFs, leaderless ORFs, or differentiating spurious from functional short ORFs [1], further compound issues with annotation. Technologies such as Ribo-seq [2] which allow the identification of regions that are actively translated, or mass spectrometry that aids peptide fragment identification have made major contributions to the deciphering of the proteome [3]. However, such data are not always readily available, may be limited to a subset of proteins for technical reasons and, in addition, condition-dependent translation means that these datasets are not necessarily representative of the complete proteome-encoding potential of an organism.

Given the issues with using experimental methods to accurately demarcate CDS regions in a genome, the development of computational methods that can assist this task is an appealing alternative. Prominent among currently available pipelines is NCBI’s Prokaryotic Genome Annotation Pipeline (PGAP) [4], that is regularly updated [5] to reflect the availability of new data and methods. This pipeline follows a well-established approach of looking for potential open reading frames in the genomic sequence and then attempting to annotate coding regions using homology-based predictions that rely primarily on Hidden Markov Model representations of protein families or, more simply, BLAST searches. A key issue, however, with relying on previously annotated sequences, is that any errors in the original annotations propagate down to the more recently sequenced genomes. This creates a snowball effect of erroneous predictions (including those of gene boundaries), reinforced with each new annotation effort [6].

Here, we propose a statistical test that differentiates coding from non-coding regions using the conservation bias across the three codon positions, resulting from the redundancy of the genetic code [7]. We apply this test to suggest improvements to the annotation of *Mycobacterium tuberculosis* (Mtb), the bacterium responsible for tuberculosis infections in humans. Our choice of species is motivated by both the importance of this pathogen, currently responsible for the largest number of deaths by a single infectious agent [8], and the fact that we can take advantage of a very large number of strains of Mtb that have been sequenced and deposited in a public database as part of the CRyPTIC project [9] in order to study variation at individual positions.

The first complete genome sequence of Mtb was assembled in 1998 [10], for the strain widely used in laboratory studies (H37Rv); annotation of this genome by the same study revealed 3924 open reading frames, and 50 functional RNAs. The Mtb genome was manually re-annotated in 2002 [11], adding 82 protein-coding genes to the previous list and suggesting length changes to a number of CDS. Several proteomics-based studies added further to the count of experimentally-evidenced protein-coding genes (see, for example, Xiong et al. [12] and other studies cited by Bespyatykj et al. [13]). More than 25 years after its sequencing, the most popular publicly accessible annotations of H37Rv still disagree: the latest Generic Feature Format (GFF) file from Mycobrowser (v5; 2024/07/11) lists 4031 CDS regions whereas NCBI’s GFF file for NC_000962.3 has 3906 CDS regions. This particular discrepancy is likely due to the lack of Mycobrowser updates in the last few years, but evidence from ribosome profiling studies suggests that the NCBI annotation may also not be comprehensively covering the Mtb proteome. Smith et al. [14], for example, identified 90 new ORFs that appear to be under purifying selection in Mtb. The confusing discrepancies seen in annotation files, both between legacy and current annotations suggest that there is room for improving CDS predictions in Mtb. The method we describe here is a step in this direction.

## 5. Theory and Implementation

### 5.1 Theory

Our proposed method takes advantage of the substitution bias within codons. In protein-coding regions under pressure to retain their function by conserving their amino acid sequence and structure, one would expect a non-uniform distribution of substitutions within codons, with the third position showing a higher rate of substitutions, due to the degeneracy of the genetic code. Our proposed test checks for the presence of bias in the counts of single nucleotide substitutions occurring in Mtb strains in the three putative codon positions and uses this bias as evidence of a protein-coding region.

Our method shares some similarity to G+C bias methods pioneered by Bibb et al. [15] who noticed that the third codon position shows increased G+C content for highly GC-rich organisms (and decreased G+C content for GC-poor ones), a property that was suggested as a way to identify protein-coding regions. This “G/C skew” was employed recently by Smith et al. [14] to support their discovery of novel ORFs in Mtb, although the observed skew in novel putative ORFs was much less pronounced than the skew among annotated protein-coding genes, suggesting lack of purifying selection for at least some of these novel ORFs. Our approach also shares some similarity with the application of the Ka/Ks test (non-synonymous versus synonymous substitution ratio, also known as dN/dS test) as suggested by Nekrutenko et al. [16]: a value of Ka/Ks <1 in a reading frame shared by two species likely indicates a protein-coding region under purifying selection. However, the application of Ka/Ks ratios is less straightforward for very closely related prokaryotic sequences (like those in the Mycobacterium Tuberculosis Complex), where this ratio tends to be larger than the generally observed ratio of bacterial genes under stabilising selection, because any deleterious non-synonymous mutations have not had time to be removed in the short time periods considered [17]. Moreover, the inference of ancestral mutations at codon level would be more complex than the approach suggested here, and its application to analysis of putative coding regions significantly more computationally intensive. Our method is a simple and robust alternative to previously suggested methods, making no assumption about the overall genomic GC content, and allowing us to search within a very narrow part of the phylogenetic tree (essentially, a single species) for the identification of protein-coding regions.

### 5.2 Reference sequences and annotations

All reference sequences used were downloaded from the NCBI Datasets service (https://www.ncbi.nlm.nih.gov/data-hub/genome/). In particular, GenBank reference GCA_000195955.2 was used as the reference sequence for *Mycobacterium tuberculosis* H37Rv. The Mycobrowser Release 4 annotation (https://mycobrowser.epfl.ch/releases) was used as the reference annotation for Mtb, as it contains a greater number of annotated CDS (4031) than the Genbank annotation (3906). In addition, the NCBI Prokaryotic Genome Annotation Pipeline (PGAP) stand-alone package (https://www.ncbi.nlm.nih.gov/genome/annotation_prok) was downloaded and run locally against the H37Rv reference sequence to form an alternative automated annotation which would be potentially informative, for example, by making use of more recently sequenced homologues.

### 5.3 Construction of the phylogenetic tree of Mtb strains

Variant data on Mtb strains was downloaded from the CRyPTIC ftp site: (http://ftp.ebi.ac.uk/pub/databases/cryptic/release_june2022/reproducibility/data_tables/cryptic-analysis-group). The main CRyPTIC dataset comprises SNPs (compared to the reference H37Rv sequence) for the full genomes of 77,680 strains of Mtb. As this large dataset is likely to contain at least some errors, a high-quality subset comprising 15,228 strains, with both genotype and phenotype data passing certain quality controls and referred to as the geno-pheno intersection (GPI) was used here as a control check.

For the GPI sub-samples, the GENOMES table was joined to the VARIANTS table, and only those isolates with the field BELONGS_GPI = True were selected.

The CRyPTIC variant dataset VARIANTS.csv.gz was filtered to retain only those variants which met the criteria IS_NULL = False, IS_FILTER_PASS = True and IS_SNP = True. For each isolate in the dataset, a concatenated list of variants was computed, retaining only one isolate where isolates had identical variant sets.

A pairwise distance matrix between retained isolates (71,054) was constructed by applying the Jukes-Cantor correction to the proportion of differing nucleotide sites between each pair of sequences, (using the variant data for each isolate). All the data manipulation steps above were carried out using custom Python scripts.

The resulting distance matrix was used to construct a neighbour joining tree using the QuickTree program [18], selected for its ability to construct phylogenies for very large sequence numbers.

### 5.4 Ancestral mutation counting

Ancestral sequences were reconstructed from the computed tree using the Fitch algorithm [19] coded in a custom Python script using ete3 [20] for efficient tree traversal. Mutation counts in sequence positions were obtained by comparing children nodes to parent nodes at each point in the tree (with two mutations counted if parent and two children had three differing nucleotides at that position; one mutation if two nucleotides differed at that position). To optimise available memory and CPU usage this was done using small sections of each sequence in parallel, and the resulting mutation counts were concatenated to provide the final mutation count dataset. Ancestral substitution counts were obtained for each nucleotide position in the reference sequence, with the exception of regions masked from sequencing (95,703 nucleotides) in the CRyPTIC study (for which no mutations were recorded) and which we refer to as the “CRyPTIC mask”. All steps were performed using custom Python scripts.

### 5.5 Substitution bias p-value

Initially, we considered a simple test of mutation bias in the third codon position based on counting the number, *n*, of (ancestral) mutations in the third nucleotide positions (relative to the start of the putative open reading frame) and comparing this to the total number of mutations, *m*, in all three positions. Under the null hypothesis of uniform distribution of mutations across all three nucleotide positions, the probability of obtaining a number of mutations in the third nucleotide position greater than or equal to *n* is *1 -F(n-1; m, 1/3)*, where *F(x; m, p)* denotes the cumulative distribution function of the binomial distribution with parameters m, p. However, to avoid the impact of positions with unusually large number of mutations, perhaps representing limitations in the tree building methodology, sequencing read errors corresponding to PE/PPE family genes, resistance related mutations or other homoplasies, additional filters were applied as described below.

Annotated CDS regions were extracted from the reference Mtb annotation and a custom Python script was used to calculate the *p*-values based on the annotated start and end positions and the mutation counts relating to the range concerned.

For any putative ORF region, the region was divided into groups of three nucleotides (putative codons). Putative codons were filtered to exclude any which contained nucleotide positions within the mask of positions excluded from sequencing, or any for which the total count of mutations across all three positions was greater than or equal to 10. For the remaining codons, the counts of mutations were computed and a *p*-value calculated as described above. To test the robustness of the *p*-value to the cut off for exclusion, we calculated the cumulative distribution of *p*-values for all annotated CDS (excluding those in the CRyPTIC mask) with different values of the large mutation count cut-off (N). The results (Fig. S1) show the statistic is relatively insensitive to this choice.

Substitution bias *p*-values were adjusted to control the false discovery rate using the Benjamini-Hochberg correction, as implemented in SciPy (False_Discovery_Control).

All custom Python scripts are available on Zenodo: https://doi.org/10.5281/zenodo.21788324.

## 6. Results

We devised a test for potential coding regions by counting single nucleotide polymorphism (SNP) substitutions occurring in Mtb strains in the three nucleotide positions within putative codons. The test relies on the expectation that SNPs are depleted in the first two codon positions compared to the third position, because of pressure to reduce non-synonymous mutations in protein-coding regions (which likely have a potentially higher impact than synonymous mutations). Such a bias is not expected in the non-coding regions.

### 6.1 Analysis of variants from the CRyPTIC strains dataset confirms the expected bias in the third codon position

Prior to applying the test to search for as yet unannotated coding regions in the Mtb genome, we looked for confirmation of the expected bias in already annotated CDS using the CRyPTIC dataset. CRyPTIC provides a dataset of all SNPs (compared to the reference H37Rv sequence) for the full genomes of 77,680 strains of Mtb. To look for conservation biases at individual positions in codons, we needed to count SNPs at all positions in the sequence. A naïve approach to counting SNPs overestimates the number of substitutions in cases of SNPs that first appeared near the root of the phylogenetic tree, and that are then propagated across a large subset of genomes belonging to the same lineage – essentially, a single ancestral mutation results in the observation of multiple SNPs in extant genomes of the same lineage. A more reliable method takes into account the phylogenetic tree structure and uses counts derived from estimates of ancestral mutations instead. Thus, the first step is to build a phylogenetic tree in order to estimate the patterns of ancestral mutations across the whole genome.

A phylogenetic tree constructed from pairwise sequence distances and the neighbour-joining algorithm (see Methods) shows the expected separation of the six major Mtb lineages, giving us confidence in the validity of the tree (Fig. S2). Using this tree topology, ancestral mutations were estimated for each position (except regions masked by CRyPTIC) using the Fitch algorithm [19] (see Methods).

We next analysed the extent to which a larger number of substitutions were observed in the third codon position, where coding degeneracy allows for synonymous mutations. Fig. 1 below shows the average ancestral substitution count per nucleotide upstream/downstream of the annotated CDS and in the first/last 50 nucleotides of the CDS, where the average is taken over all annotated CDS in Mtb with a minimum intergenic length upstream/downstream of 100 nucleotides. As expected, substitutions in the CDS show a strong bias to the third nucleotide position and a slight bias to the first nucleotide position (reflecting the smaller level of coding degeneracy in this position). It is also interesting that the mutation rate in the upstream intergenic region appears to be slightly higher than that in the downstream intergenic region (means of upstream/downstream mutations per nucleotide are 0.43 and 0.41; *p*-value for Mann Whitney U test is 7.5e-6; see also Discussion).

**Fig. 1.**
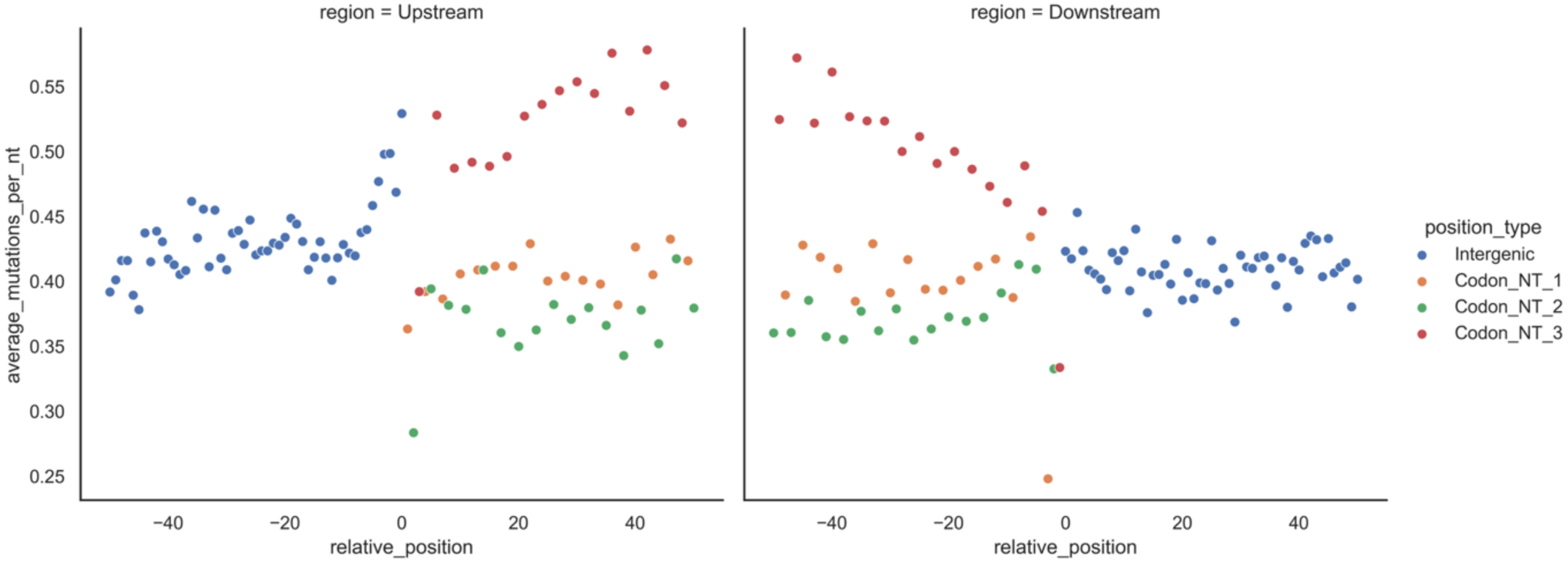
Bias of ancestral substitution counts per nucleotide in annotated CDS regions of Mtb. Average ancestral substitution counts per nucleotide in annotated CDS regions of Mtb show the expected bias towards higher substitution counts in the third codon position (red dots). The first and last 50 nucleotides are shown (0 to 50 on the left; -50 to 0 on the right) alongside 50 upstream and 50 downstream nucleotides respectively (CDS with shorter upstream or downstream regions have been excluded from this calculation). The isolated dots close to position zero correspond to the start and stop codons (all common start codons in mycobacteria have T in the second position and all stop codons have T in the first position, hence the very low mutation rates at NT_2 and NT_1 respectively in the upstream and downstream plots). Blue: non-CDS positions; orange: CDS, codon position 1; green: CDS, codon position 2; red: CDS, codon position 3.

### 6.2 A statistical test for measuring the bias in substitution in the third codon position recognises annotated CDS regions

We devised a test for mutation bias in the third codon position, using the null hypothesis of uniform distribution of mutations across the three codon positions. We first examined whether the test was able to recognise annotated coding regions by assigning low *p*-values to their observed distribution of mutations. Applying the test to all 3750 annotated CDS with a minimum 50% of bases sequenced by CRyPTIC (i.e. not in the CRyPTIC mask; see also Methods) we found that 83% of the CDS regions had *p*-values lower than 0.05 (71% had *p*-values below 1e-4; see Fig. S3).

Next, we examined the behaviour of the test when applied to two different types of regions in the genome. First, we generated the set of all maximal open reading frames (mORFs) in Mtb with a minimum length of 50 nucleotides (see Methods); maximal in the sense that it is not possible to extend the sequence further upstream to reach an alternative start codon without first encountering an in-frame stop codon (Fig. S4A, Fig. S4B). There are 63,720 of these. We eliminated overlapping mORFs on opposite strands, where the impact of a third nucleotide substitution would affect mORFs on both strands (Fig. S4C). Finally, we excluded any overlapping more than 50% with the CRyPTIC mask, which resulted in 39,726 remaining mORFs. We then focused on the two “extreme” cases (Fig. 2): (a) those sharing a stop codon with an annotated CDS (and therefore the start codon is either the same as in the annotation, or extends the annotated region further upstream to an alternative maximal start codon) (3,739); and (b) those situated solely in an intergenic region without any overlap (2,451).

**Figure 2.**
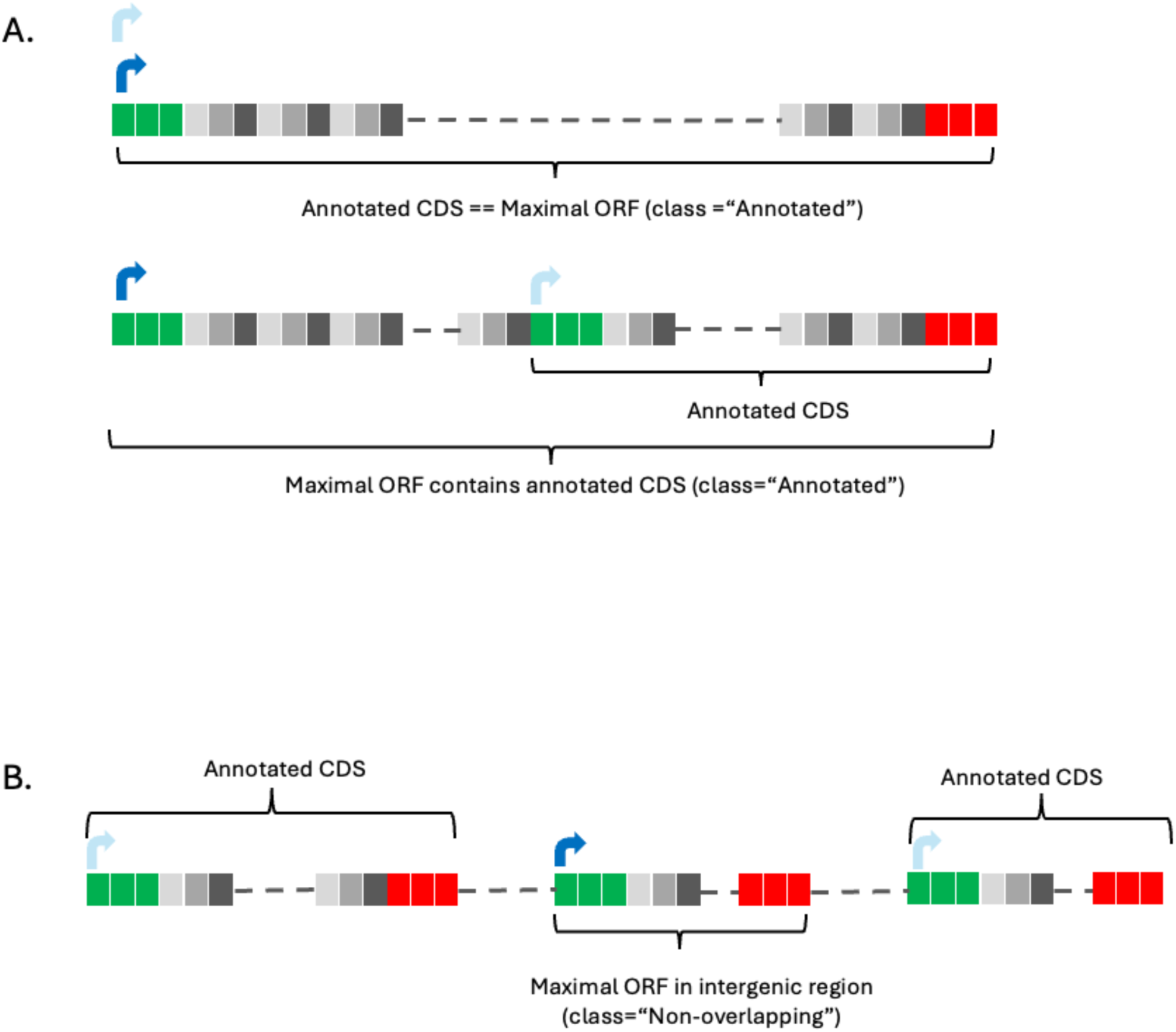
Classification of maximal ORFs in relationship to known annotated CDS. A) The maximal ORF shares the stop codon with an annotated CDS and is either identical to the annotated CDS or extends further upstream (“Annotated”). B) The maximal ORF lies in the intergenic region between two annotated CDS but does not overlap either of them (“No O/L”). Additional possibilities for mORFs are shown in Fig. S5.

Fig. 3 shows the cumulative distribution of *p*-values for these two types of maximal ORF regions (see Fig. S6 for cumulative distribution of *p*-values for all four mORF possibilities). The mORFs not overlapping any annotated CDS show an almost uniform distribution of *p*-values, as would be expected for non-coding regions, whereas ORFs identical to or including annotated CDS are dominated by very low p-values. The remaining two types of mORFs also behave as expected (Fig. S6).

**Figure 3.**
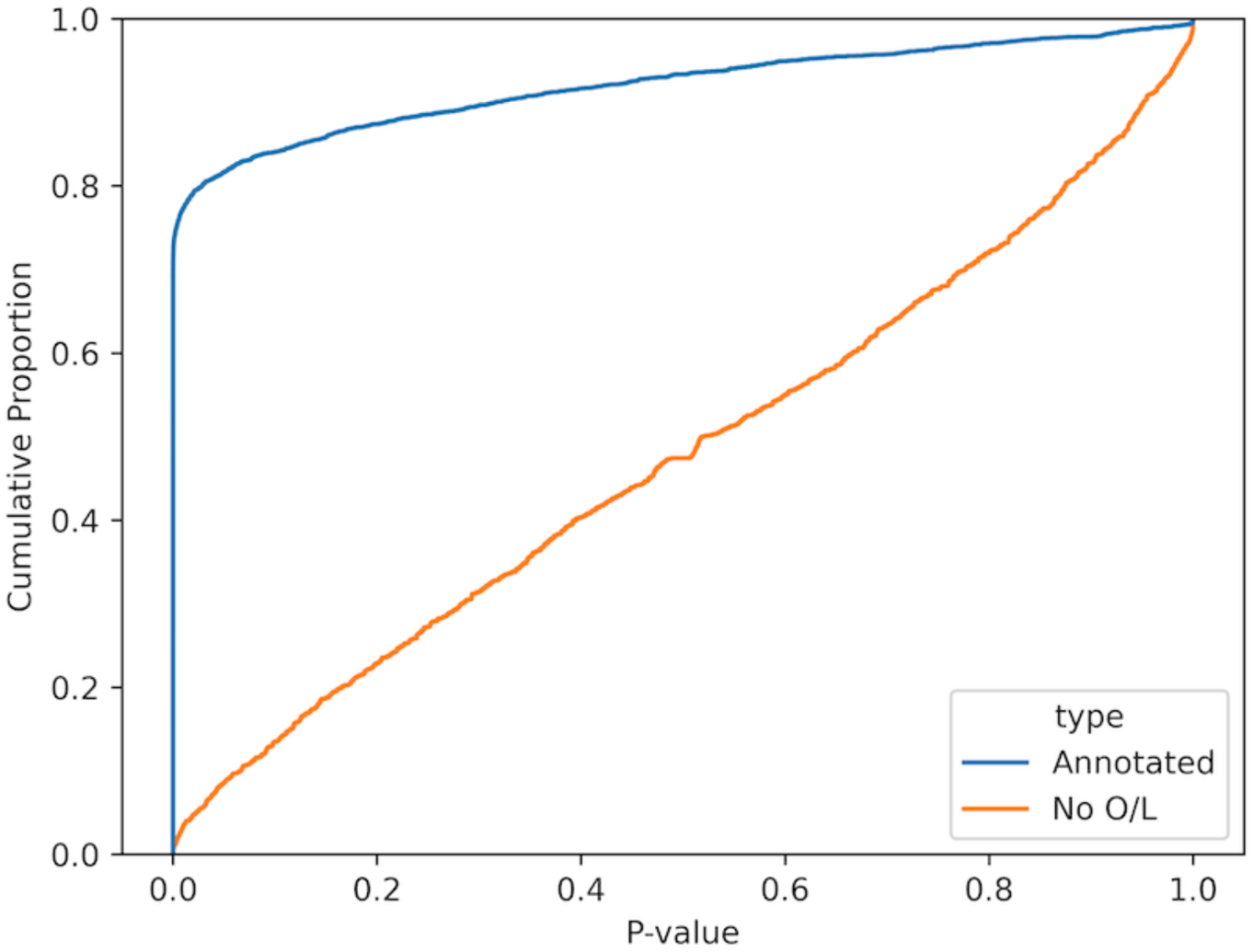
Substitution bias *p*-values in two different regions of the Mtb genome. Scores are shown by category depending on whether the region overlaps an existing CDS annotation in-frame or covers solely a non-annotated region of the genome. *P*-values are distributed as expected (uniformly for non-coding regions and with a strong bias towards lower values for coding regions).

Given that the test behaved as expected with known annotated CDS, in the next section we consider its use to identify potential novel CDS.

### 6.3 Application of the test supports a coding role for some non-annotated open reading frames and suggests reading frame extensions in a number of annotated CDS

We proceeded to apply the test to generate a list of unannotated CDS candidates by searching for ORFs which had homologous regions in other mycobacterial species and which showed significant 3rd position substitution bias in Mtb.

We performed BLAST searches for all mORFs in Mtb with no more than 30% of the mORF length overlapping with annotated CDS in the Mycobrowser annotation. Reciprocal best hit searches were made against a database of the complete set of mORFs in a reference set of 198 Mycobacterial species (see Table S1). We considered Mtb mORFs to be plausible candidates for CDS if they satisfied two BLAST alignment conditions – (a) high sequence similarity (BLAST E-value < 1e-7) to an mORF in that species and (b) the end points of the query and target alignment were within 15 nucleotides of their respective stop codons. 3250 regions met these conditions and 128 of these met the additional condition of being found in at least 5 more species, in addition to Mtb (see Table S2 for all region information). We calculated the substitution bias *p*-values for each region and ran the H37Rv full sequence through the NCBI Prokaryotic Genome Annotation Pipeline (PGAP) [4] to identify regions which might be highlighted by a sequence homology pipeline that makes use of the increased number of genomes sequenced since the publication of the standard annotation.

Table 1 below shows positions of regions corresponding to substitution bias (adjusted) *p*-values <= 0.01. The 50S ribosomal protein L28 appears to be an omission from Mycobrowser. In addition, two of the remaining candidates are suggested by PGAP (one of which appears as a hypothetical protein in the standard Genbank annotation [11]). Some correspond to regions identified as actively translated in a ribosomal profiling study [14]. We believe the candidates without annotation in any of these sources are CDS candidates meriting future experimental investigation.

**Table 1:** Novel CDS candidates satisfying BLAST homology thresholds to mycobacterial open reading frames and with substitution bias p-values <= 0.01.

| **Coordinates in NC_000962.3**<br>**(start, stop, strand, length)** | **Coordinates in NC_018143.2** | **Count of species** | **Genbank annotation match** | **New PGAP run annotation match** | **Substitution bias (adjusted) p-value** | **Comments** |
|---|---|---|---|---|---|---|
| (3331854, 3332048, 1, 192) | 3331864..3332058 | 112 | 50S ribosomal protein L28 | 50S ribosomal protein L28 | 0 | This is locus Rv2975a; annotation is missing in Mycobrowser but present in GenBank. |
| (3874749, 3874823, -1, 72) | 3874928..3875002 | 10 | Unmatched | Unmatched | 1.10 E-10 | Overlaps pseudogene RVBD_RS18245 on the opposite strand in the Genbank annotation; in Mycobrowser our prediction falls in the intergenic region between Rv3453 and Rv3454. Start of our region is close to where the frame shift is predicted in the pseudogene. |
| (2124830, 2125048, -1, 216) | 2124837..2125055 | 30 | Unmatched | Bacterioferritin-associated ferredoxin | 4.85E-10 | Intergenic region between Rv1875 and Rv1876 (in Mycobrowser). In the new annotation (NC_018143.2), it overlaps the (2Fe-2S)-binding protein RVBD_RS21285 (NC_018143.2:2124837..2125049(-)) and is in-frame with it. |
| (1836808, 1836894, 1, 84) | 1836815..1836901 | 8 | Unmatched | Unmatched | 4.28E-09 | Overlaps part of Rv1632c on the opposite strand (with overlapping signal of 3rd nt). |
| *(3331829, 3332086, -1, 255)* | 3331839..3332096 | 28 | *Unmatched* | *Unmatched* | *4.28E-09* | *Approximate reverse reading frame for (3331854, 3332048,1,192)* |
| *(2124849, 2125094, 1, 243)* | 2124837..2125055 | 28 | *Unmatched* | *Unmatched* | *7.50E-09* | *Approximate reverse reading frame for (2124829, 2125048, -1)* |
| (908015, 908113, -1, 96) | 908018..908116 | 104 | Unmatched | Unmatched | 7.84E-08 | Intergenic between Rv0813c and Rv0814c (in Mycobrowser); In NC_018143.2 overlaps by 4 nucleotides the new annotation for the upstream gene Rv0183c (no overlapping signal of 3rd nt). Additional support: Novel ORF (Smith); Ribo-RET (Smith); TSS at NC_018143.2:908120, -1 (630 reads)(Ju) |
| (781238, 781681, -1, 441) | 781241..781684 | 1 | Unmatched | Unmatched | 1.12E-05 | Overlaps Rv0682 on the opposite strand (with overlapping signal of 3rd nt); also overlaps with Rv0681 but without overlapping signal. |
| (3591440, 3591619, 1, 177) | 3591437..3591616 | 1 | Unmatched | Unmatched | 9.99E-05 | Overlaps Rv3213c on the opposite strand (with overlapping signal of 3rd nt) and is then covering part of the intergenic region prior to Rv3214 (gpm2). |
| (3597711, 3597986, 1, 273) | 3597708..3597983 | 1 | Unmatched | Unmatched | 0.00057 | Overlaps Rv3221c on the opposite strand (with overlapping signal of 3rd nt); also overlaps a smaller part of RVBD_RS23695 (not annotated on Mycobrowser but present in NC_018143.2) on the same strand (no overlapping signal of 3rd nt). |
| (4200333, 4200422, -1, 87) | 4200511..4200600 | 1 | Unmatched | Unmatched | 0.00072 | Overlaps Rv3754 (whose annotation has been extended by 13 codons upstream in NC_018143.2 compared to the Mycobrowser annotation) on the opposite strand (with overlapping signal of 3rd nt) |
| (4323384, 4323542, -1, 156) | 4323562..4323720 | 6 | Unmatched | Unmatched | 0.00092 | Overlaps Rv3849 on the opposite strand (with overlapping signal of 3rd nt) |
| (31824, 31967, -1, 141) | 31824..31967 | 52 | Unmatched | Hypothetical protein | 0.0016 | Intergenic region between Rv0028 and Rv0029 (in Mycobrowser). Annotated as hypothetical protein RVBD_RS22370 in NC_018143.2. Additional support: Novel leaderless ORF (Smith); TSS at 31967 (both Shell and Ju) |
| (934210, 934467, 1, 255) | 934213..934470 | 1 | Unmatched | Unmatched | 0.0033 | Intergenic region between Rv0837c and Rv0838 (in both Mycobrowser and NC_018143.2). |
| (2718786, 2718896, 1, 108) | 2718796..2718906 | 1 | Unmatched | Unmatched | 0.0037 | Overlaps Rv2421c on the opposite strand in Mycobrowser (with overlapping signal of 3rd nt). Also overlaps additional new annotated hypothetical protein RVBD_RS23520 in NC_018143.2 on the opposite strand (no overlapping signal) |
| *(31828, 31995, 1, 165)* | 31828..31995 | 13 | *Unmatched* | *Unmatched* | *0.00964* | *Approximate reverse reading frame for (31823, 31967,-1)* |

Coordinates are reported starting at position 1 for both the assembly used by Mycobrowser (NC_000962.3) and the newer assembly, NC_018143.2. Length is the length of the CDS minus the stop codon. Reported putative CDS regions cannot by definition overlap an existing Mycobrowser annotation by more than 30% of their length. “Count of species” is the number of species with orthologues found among the 215 set of reference species searched with blast. Rows in italics correspond to predictions that significantly overlap other entries in the table but correspond to the reverse reading frame. As Mycobrowser annotation was used to define non-annotated regions, the Genbank annotation match refers to whether the corresponding Genbank file (NC_000962.3) contains instead an annotation for the region reported. Regions highlighted in green are either already annotated as CDS outside Mycobrowser, or have additional support from studies reporting novel ORFs, translation start sites or transcription start sites matching our prediction (“Smith”: Smith et al. 2022 [14]; “Ju”: Ju et al., 2024 [21]; “Shell”: Shell et al., 2015 [22]). Regions in grey are likely identified by the test because at least part of the prediction overlaps with existing CDS annotations (or pseudogenes) that dilute the signal (because of the overlap in the third nucleotide of their codons). The region in salmon is the only prediction in this table that is purely intergenic in both annotations examined but does not have support from other studies.

We also applied the test to determine the presence of upstream regions in annotated genes which could contain alternative start codons making the CDS longer without introducing any intervening stop codons. To do this, we associated each annotated CDS with its unique mORF. Where the mORF was longer than the CDS, this represented a viable reading frame extension. We calculated substitution bias *p*-values for the section of the mORF not already contained in the CDS. We found 50 extensions to open reading frames that are associated with significant substitution bias (*p*-values <= 0.01; see Table S3). In nine cases these correspond to predictions made in De Jesus et al. [23], however the majority are not predicted. An example of a proposed extension to the annotation of Rv0496, a conserved hypothetical protein with similarity to exopolyphosphatases, is depicted in Fig. 4.

**Figure 4.**
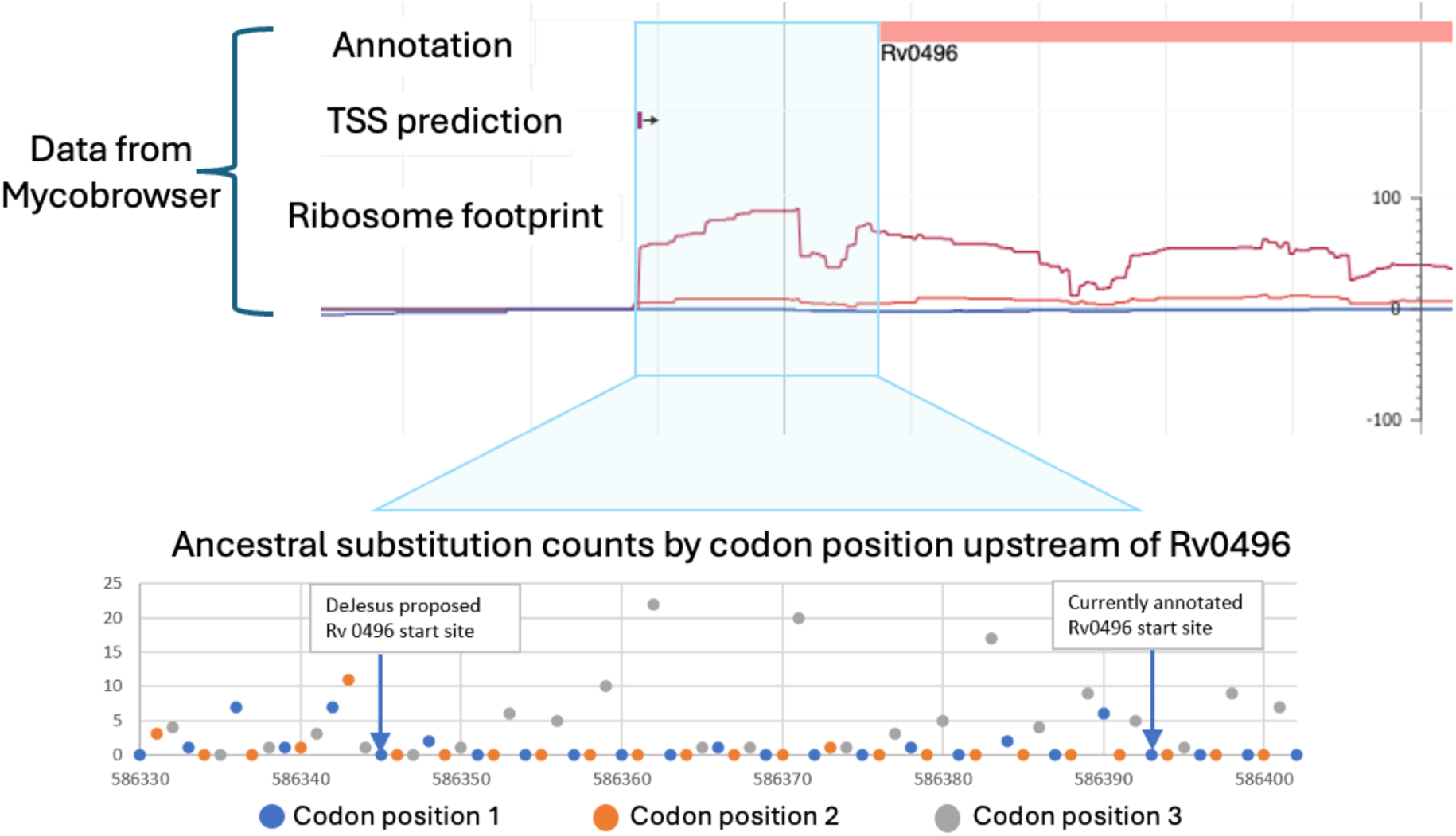
Example of a proposed extension to Mtb annotation. The official annotation of H37Rv puts the gene locus Rv0496 at coordinates: 586394-587380. Our substitution bias test (bottom plot) suggests that a bias in the mutation counts (raw mutation counts depicted on the y-axis) exists already within a window of ∼50 nucleotides upstream of the currently annotated translation start site; this agrees with transcriptional start site (TSS) predictions from the Shell et al. study [22] and the ribosome footprint profile from Mycobrowser, as well as the translation start site from the De Jesus et al. study [23].

## 7. Discussion

We introduce here a test that allows annotation of coding regions in a genome, given a large dataset of mutations derived from sequences of strains. The test looks for substitution bias in the third codon position and is not affected by the GC content of the genome, nor does it rely on the predicted CDS having homologues in other species. Application of the test, however, requires the availability of substantial amounts of mutation data to allow estimates of bias in the three codon positions.

How well does the test perform? We showed that, for the case of the *Mycobacterium tuberculosis* reference genome, the test returns the expected results for maximal ORFs overlapping annotated CDS, as well as those overlapping regions with no annotation. Some of our predictions for regions that are not included in the current annotation have supporting evidence from a) prior predictions by other computational studies and b) ribosome footprinting data. Additional support may come from comparative genomics showing discrepancies in the annotation between related species, or additional ribosome profiling studies that could indicate the regions are being actively translated under conditions that have not yet been explored.

Where our test might fail, we would expect false negatives to dominate over false positives, as it is unlikely to observe a substitution bias such as the one we test for, where the DNA sequence does not code for amino acids. We expect false negatives in CDS regions where a) there are too few mutations to observe any positional bias (the power of the test is decreased in such cases); b) the data is distorted due to low sequence diversity (mutations are not fixed and overall sequence diversity is low); and c) positive selection is acting on some mutations distorting the data.

On average, we observed higher rates of mutation in the 5’ intergenic region preceding a CDS as compared with the 3’ region for the same CDS. Although regulatory elements can be found downstream of bacterial coding sequences, one might expect that there are more regulatory elements upstream of the start codon (for example, the promoter region, the Shine-Dalgarno sequence, or riboswitches) than downstream of it. We thus, naively, might expect more mutations in the 3’ region, as pressure to preserve the regulatory elements might eliminate more mutations from the 5’ end. However, in this study, we analysed data that originated from closely related strains of a single species, and we think that as these strains are adapting to their environment niches, it may be easier for them to control gene expression by altering non-coding regulatory elements, often located in the 5’ region, rather than adjusting the levels of transcription factors controlling protein networks. Support for this hypothesis comes from a study showing that mutations disrupting transcriptional start sites allow differential regulation of gene expression between the clades of the Mycobacterium tuberculosis complex [24], which in turn allows adaptation to varying environmental cues. Another, more prosaic explanation may be that the way we defined the regions, we could be both missing some of the 5’ regulatory elements that are located more than 50nt upstream of the start codon and some of these elements may be located far enough upstream to overlap the 50nt past the stop codon of the previous CDS, thus diluting the signal from the 3’ regions. The origin of this imbalance could be the focus of a future study.

## 8. Conclusion

We developed a statistical test that identifies CDS regions by the substitution bias expected in the third codon position and applied it to the reference genome of *Mycobacterium tuberculosis*. The test suggests that several regions that have not been included previously in the annotation of coding regions in this genome may be new CDS or form an extension to existing CDS regions; future experiments could test the validity of these predictions. Moreover, as sequencing data continues to accumulate, the test could be applied in the future to other bacterial genomes of interest.

## 9. Author statements

### 9.1 Author contributions

NTU: conceptualization; methodology; software; data curation; formal analysis; investigation; resources; visualization; writing – original draft; writing – review and editing.

JS: data curation; investigation; writing – review and editing; visualization

SJK: writing-review and editing; funding acquisition; project administration; supervision

IN: methodology; investigation; data curation; resources; visualization, writing – original draft; writing – review and editing; funding acquisition; project administration; supervision

### 9.2 Conflicts of interest

The authors declare that there are no conflicts of interest.

### 9.3 Funding information

JS was the recipient of a Bloomsbury Colleges PhD studentship (LIDo programme, 2020-2024).

NTU and IN were partly supported by the AdapTB consortium (ICRAD/BBSRC; grant ref: BB/X020118/1).

SLK was partly supported by the AdapTB consortium (ICRAD/BBSRC; grant ref: BB/X020088/1).

## 9.4 Acknowledgements

IN, SLK and NU gratefully acknowledge funding by ICRAD’s 2nd transnational Call “One Health Approach to Zoonoses Research and Innovation”, as part of the AdapTB consortium.

## Notes

https://doi.org/10.5281/zenodo.21788324

### Competing Interest Statement

The authors have declared no competing interest.

## References

1. Storz G, Wolf YI, Ramamurthi KS. Small Proteins Can No Longer Be Ignored. Annu Rev Biochem 2014;83:753–777.

2. Ingolia NT, Ghaemmaghami S, Newman JRS, Weissman JS. Genome-Wide Analysis in Vivo of Translation with Nucleotide Resolution Using Ribosome Profiling. Science 2009;324:218–223.

3. Han X, Aslanian A, Yates JR. Mass spectrometry for proteomics. Curr Opin Chem Biol 2008;12:483–490.

4. Tatusova T, DiCuccio M, Badretdin A, Chetvernin V, Nawrocki EP, et al. NCBI prokaryotic genome annotation pipeline. Nucleic Acids Res 2016;44:6614–6624.

5. Li W, O’Neill KR, Haft DH, DiCuccio M, Chetvernin V, et al. RefSeq: expanding the Prokaryotic Genome Annotation Pipeline reach with protein family model curation. Nucleic Acids Res 2021;49:D1020–D1028.

6. Richardson EJ, Watson M. The automatic annotation of bacterial genomes. Brief Bioinform 2013;14:1–12.

7. Crick FHC. Codon—anticodon pairing: The wobble hypothesis. J Mol Biol 1966;19:548–555.

8. World Health Organization Fact Sheet on Tuberculosis. https://www.who.int/news-room/fact-sheets/detail/tuberculosis (2025, accessed 29 November 2026).

9. The CRyPTIC Consortium. A data compendium associating the genomes of 12,289 Mycobacterium tuberculosis isolates with quantitative resistance phenotypes to 13 antibiotics. PLOS Biol 2022;20:e3001721.

10. Cole ST, Brosch R, Parkhill J, Garnier T, Churcher C, et al. Deciphering the biology of Mycobacterium tuberculosis from the complete genome sequence. Nature 1998;393:537–544.

11. Camus J-C, Pryor MJ, Médigue C, Cole ST. Re-annotation of the genome sequence of Mycobacterium tuberculosis H37Rv. Microbiology 2002;148:2967–2973.

12. Xiong Y, Chalmers MJ, Gao FP, Cross TA, Marshall AG. Identification of *Mycobacterium t uberculosis* H37Rv Integral Membrane Proteins by One-Dimensional Gel Electrophoresis and Liquid Chromatography Electrospray Ionization Tandem Mass Spectrometry. J Proteome Res 2005;4:855–861.

13. Bespyatykh JA, Shitikov EA, Ilina EN. Proteomics for the Investigation of Mycobacteria. Acta Naturae 2017;9:15–25.

14. Smith C, Canestrari JG, Wang AJ, Champion MM, Derbyshire KM, et al. Pervasive translation in Mycobacterium tuberculosis. eLife 2022;11:e73980.

15. Bibb MJ, Findlay PR, Johnson MW. The relationship between base composition and codon usage in bacterial genes and its use for the simple and reliable identification of protein-coding sequences. Gene 1984;30:157–166.

16. Nekrutenko A, Makova KD, Li W-H. The *K*_A_ / *K*_S_ Ratio Test for Assessing the Protein-Coding Potential of Genomic Regions: An Empirical and Simulation Study. Genome Res 2002;12:198–202.

17. Rocha EPC, Smith JM, Hurst LD, Holden MTG, Cooper JE, et al. Comparisons of dN/dS are time dependent for closely related bacterial genomes. J Theor Biol 2006;239:226–235.

18. Howe K, Bateman A, Durbin R. QuickTree: building huge Neighbour-Joining trees ofprotein sequences. Bioinformatics 2002;18:1546–1547.

19. Fitch WM. Toward Defining the Course of Evolution: Minimum Change for a Specific Tree Topology. Syst Biol 1971;20:406–416.

20. Huerta-Cepas J, Serra F, Bork P. ETE 3: Reconstruction, Analysis, and Visualization of Phylogenomic Data. Mol Biol Evol 2016;33:1635–1638.

21. Ju X, Li S, Froom R, Wang L, Lilic M, et al. Incomplete transcripts dominate the Mycobacterium tuberculosis transcriptome. Nature 2024;627:424–430.

22. Shell SS, Wang J, Lapierre P, Mir M, Chase MR, et al. Leaderless Transcripts and Small Proteins Are Common Features of the Mycobacterial Translational Landscape. PLOS Genet 2015;11:e1005641.

23. DeJesus MA, Sacchettini JC, Ioerger TR. Reannotation of translational start sites in the genome of Mycobacterium tuberculosis. Tuberculosis 2013;93:18–25.

24. Chiner-Oms Á, Berney M, Boinett C, González-Candelas F, Young DB, et al. Genome-wide mutational biases fuel transcriptional diversity in the Mycobacterium tuberculosis complex. Nat Commun;10. Epub ahead of print 5 September 2019. DOI: 10.1038/s41467-019-11948-6.

