## Supplementary Figures S1-S6 for "A phylogeny-aware test for substitution bias in the third codon position extends the annotation of coding regions in the *Mycobacterium tuberculosis* genome"

A.

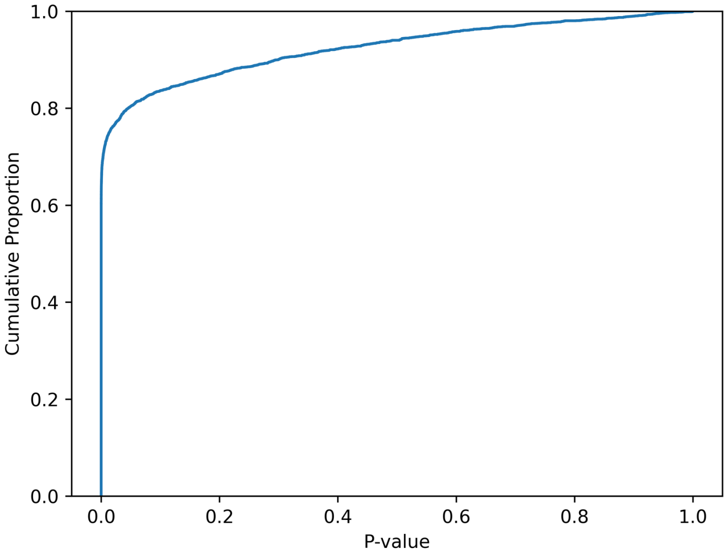


B.

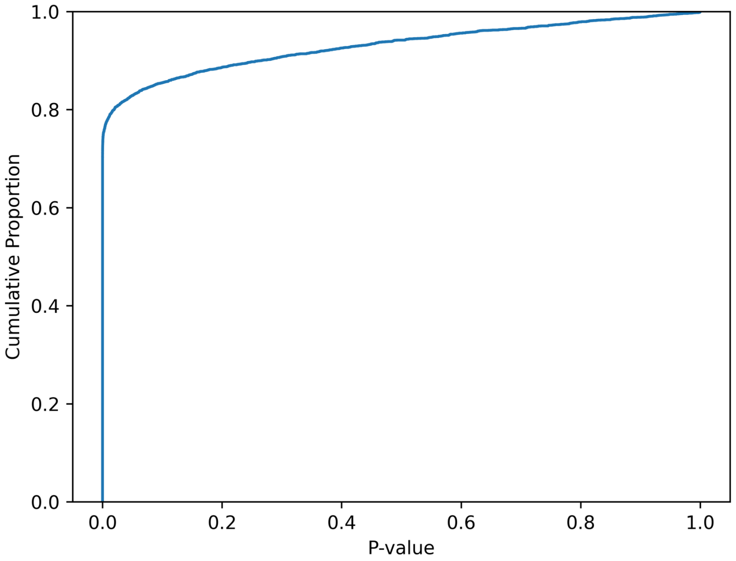


C.

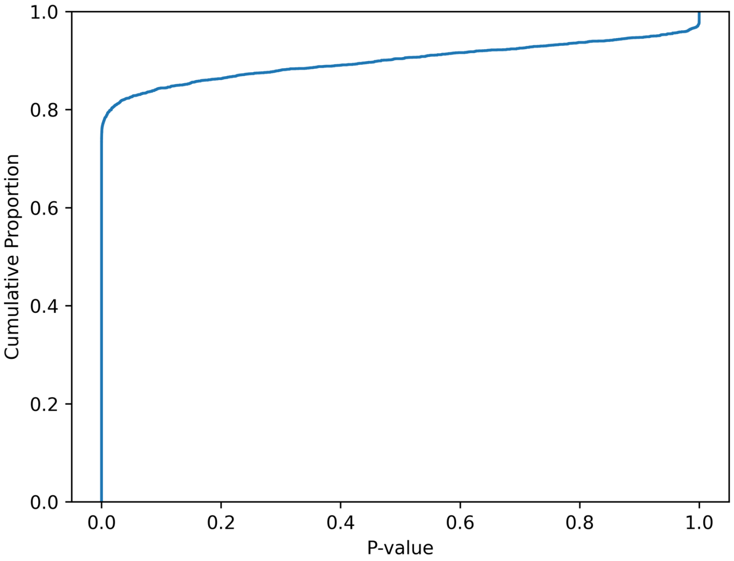


**Figure S1**

**Sensitivity of *p*-value distribution in annotated CDS to choice of mutation count cut-off**

The mutation count cut-off (N) has little influence on the *p*-value distribution in annotated CDS regions. a) N=5; b) N=10; c) N=10000

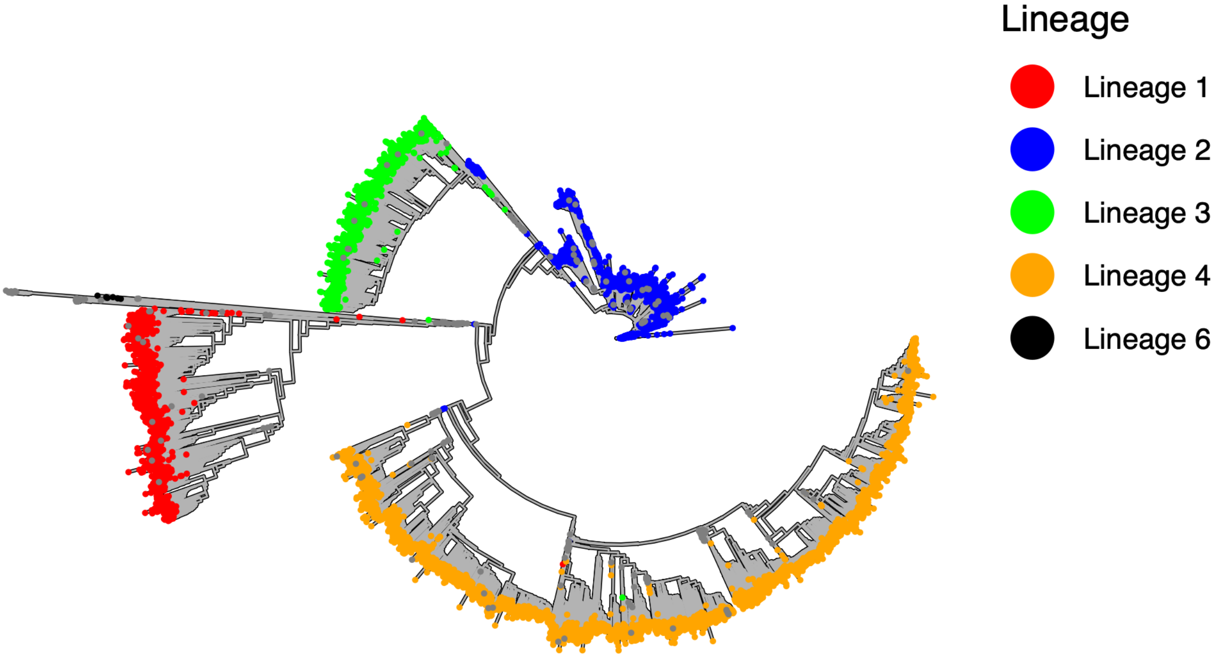


**Figure S2**
**A neighbour-joining phylogenetic tree reflects the true phylogeny of the Mtb strains included in our study**
Clustering of the six primary lineages of Mtb on the neighbour-joining tree obtained from the GPI dataset validates the overall tree topology and increases our confidence that this tree reflects the true phylogeny of the strains included in this study.

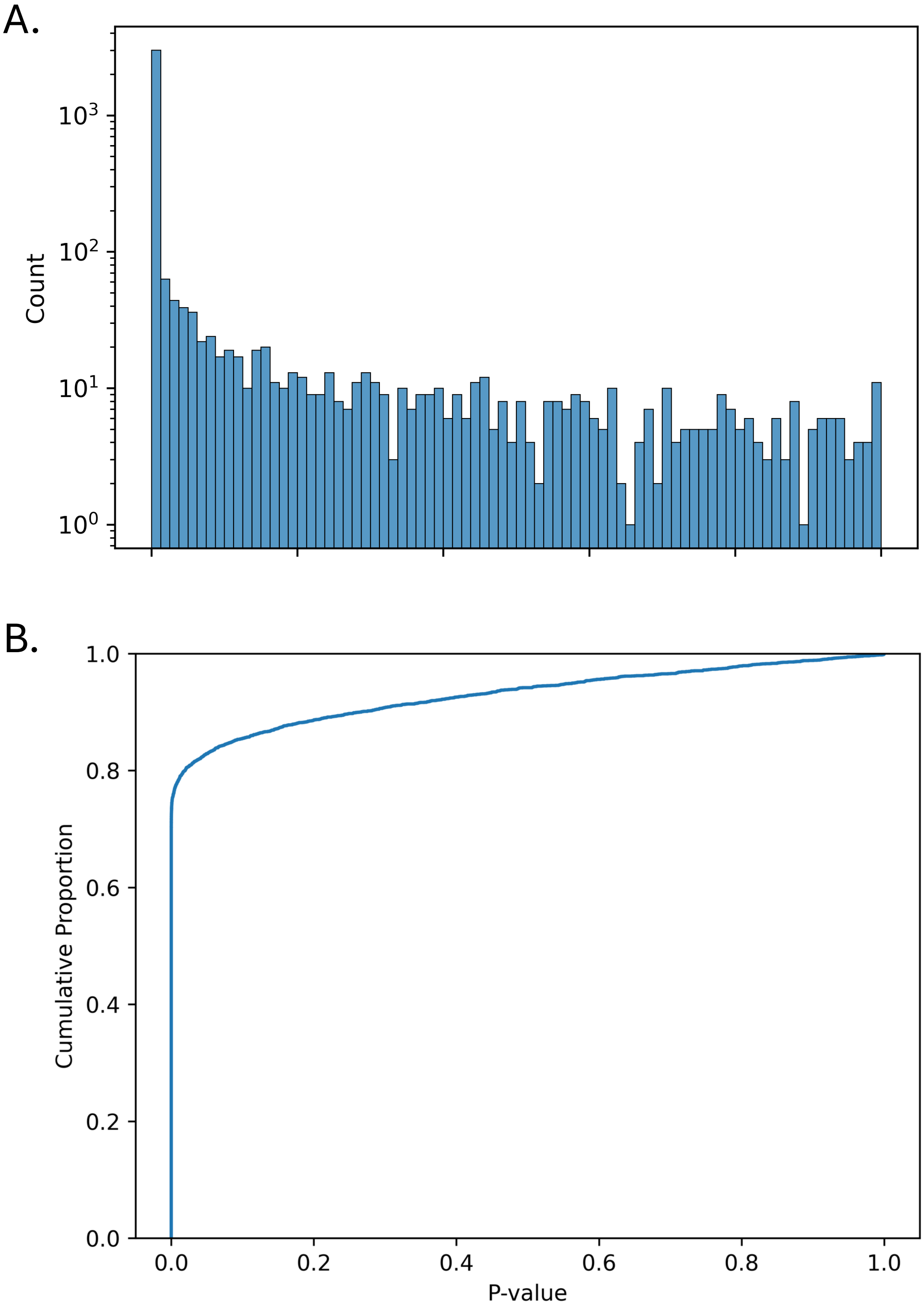



**Figure S3**
**Distribution of *p*-values for bias in substitution in third codon position test**
(A) Distribution of binomial test *p*-values and (B) cumulative distribution function of *p*-values for regions annotated as CDS in Mycobrowser. The test’s null hypothesis is that mutations are uniformly distributed across the three codon positions.

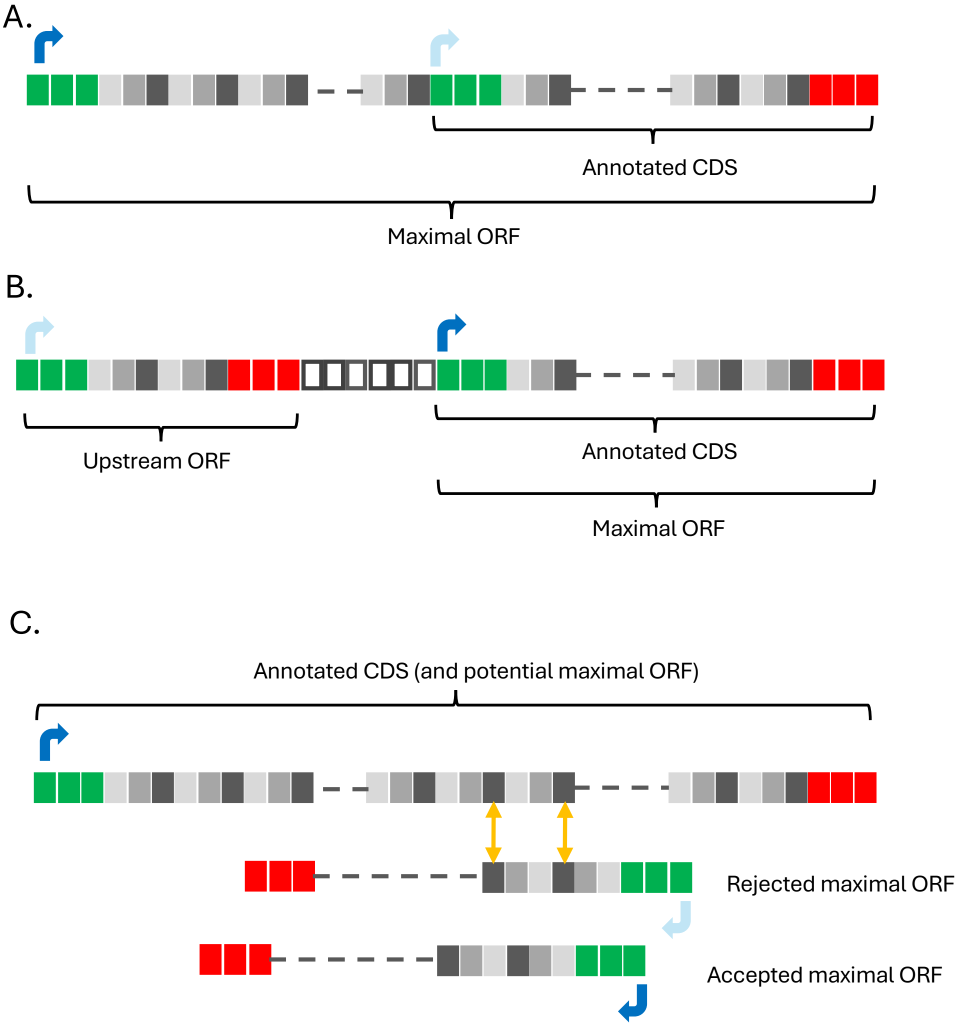


**Figure S4**

**Simplified diagram of the definition of maximal ORFs and rejection/acceptance of a maximal ORF based on its overlap with maximal ORFs on the opposite strand**. A) The maximal ORF contains a previously annotated CDS but starts at an in-frame upstream start codon. B) The maximal ORF coincides with the annotated CDS because it cannot be extended further upstream (due to an in-frame stop codon). C) Smaller mORF on the opposite strand is rejected because of potentially confusing signal from the third nucleotide codon position overlapping the equivalent positions on the other strand. Nucleotides shown as rectangular shapes (green=start codon; red=stop codon; light, medium and dark grey are $1^{st}$, $2^{nd}$ and $3^{rd}$ codon positions in the frame of translation; white rectangles with black outline are nucleotides outside an open reading frame). Light blue arrows indicate the start of translation for known CDS; dark blue arrows indicate the start of translation for maximal ORFs used in this study). The orange arrows indicate the overlap of the third codon position in the two strands which results in the smaller ORF being rejected from this study.

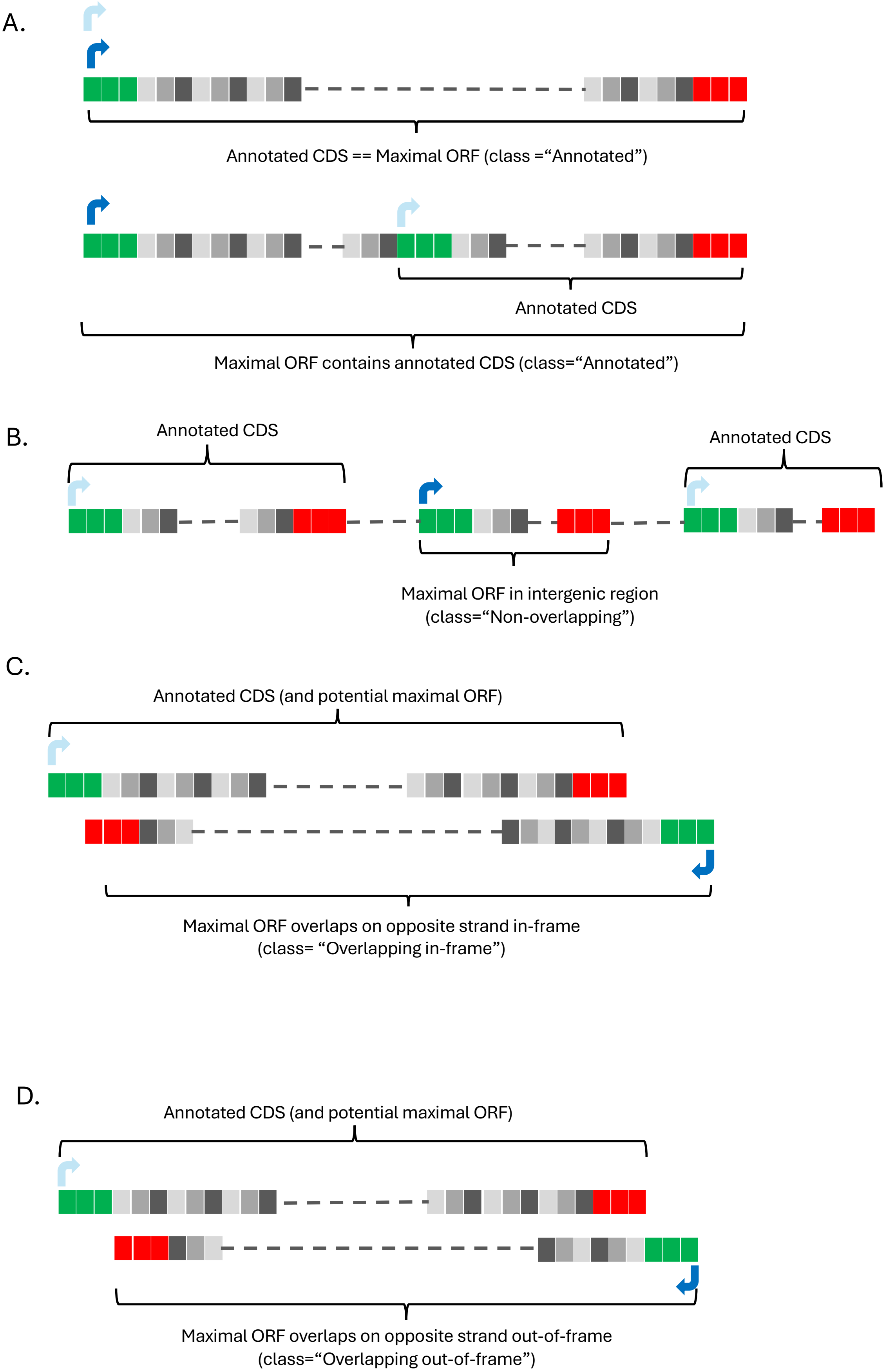



**Figure S5. Classification of maximal ORFs in relationship to known annotated CDS.**

A) The maximal ORF shares the stop codon with an annotated CDS and is either identical to the annotated CDS or extends further upstream. B) The maximal ORF lies in the intergenic region between two annotated CDS but does not overlap either of them. C) The maximal ORF overlaps an annotated CDS on the opposite strand and is “in-frame” with it, in the sense that their third codon nucleotides overlap. D) The maximal ORF overlaps an annotated CDS on the opposite strand and is out-of-frame with that CDS.

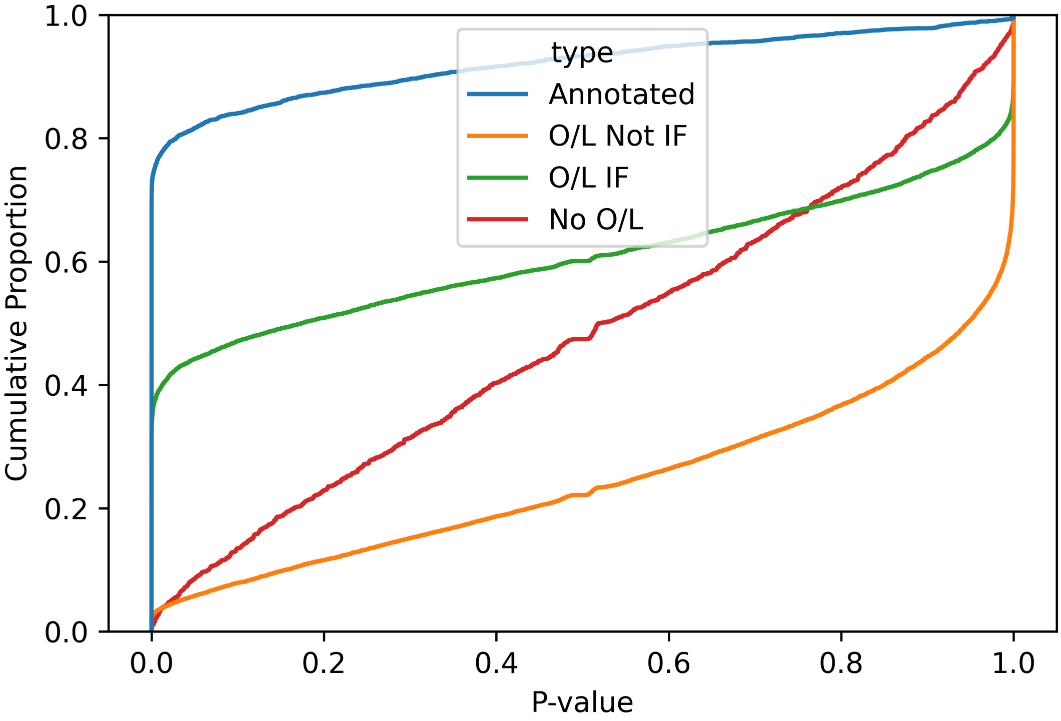



**Figure S6. Substitution bias *p*-values in different regions of the Mtb genome**. Scores are shown by category depending on whether the region is annotated, overlapping (O/L) in-frame (IF) or not in-frame (Not IF) of an annotated CDS and regions not overlapping with any annotated CDS (No O/L).
